# The α4 helix of the membrane protein chaperone PEX19 promotes substrate solubility and complex stability

**DOI:** 10.64898/2026.12.17.774979

**Authors:** Eunbin Lee, Modinat Wuraola Akinboade, Jae Ho Lee, Hyunju Cho

**Author notes:** For correspondence: Jae Ho Lee,; Hyunju Cho.

## Abstract

The efficient delivery and insertion of peroxisomal membrane proteins (PMPs) are essential for peroxisome biogenesis and function. The cytosolic chaperone PEX19 protects newly synthesized PMPs from aggregation and mediates their delivery to peroxisomes. Although the α1 helix of PEX19 is a well-characterized substrate-binding region, the contribution of other regions of its C-terminal domain to stable substrate binding remains unclear. Here, we combined AlphaFold3 predictions with biochemical and kinetic analyses to investigate how PEX19 recognizes and protects the peroxisomal tail-anchored membrane protein PEX26.

Deletion of the C-terminal tail (CT) from a PEX26 model substrate reduced predicted contact probabilities between its transmembrane domain (TMD) and PEX19 and impaired PEX19-mediated protection from aggregation. Analysis of the predicted interface identified the α4 helix of PEX19 as a candidate region for CT recognition. A PEX19 mutant carrying three arginine substitutions within the α4 helix was less effective than wild-type PEX19 at maintaining the solubility of both purified and newly synthesized PEX26 model substrates.

Biolayer interferometry indicated that these substitutions increased the estimated dissociation rate constant of the PEX19–PEX26 complex approximately 20-fold, despite only a modest difference in the association rate constant, indicating a significant destabilization of the complex. Our findings identify the α4 helix as an important determinant of PEX26 solubility and PEX19–PEX26 complex stability, consistent with a potential bidentate recognition model in which PEX19 may engage both the TMD and CT of PEX26 to maintain substrate solubility during peroxisomal targeting.

## Introduction

Peroxisomes are essential organelles that contribute to cellular lipid metabolism and redox homeostasis (1, 2). The formation and maintenance of functional peroxisomes require the coordinated import of matrix proteins and proper assembly of the peroxisomal membrane (3, 4). In particular, the targeting and insertion of peroxisomal membrane proteins (PMPs) are critical for establishing and maintaining peroxisomal membrane function (1, 4). These processes are mediated by several peroxins, including PEX19 and PEX3, which play distinct roles in peroxisomal membrane biogenesis (5–8). Defects in peroxisome biogenesis caused by mutations in PEX genes can lead to Zellweger spectrum disorders, which are characterized by multisystem dysfunction, including neurodevelopmental impairments and liver dysfunction (9, 10).

Targeting PMPs presents a particular challenge since their hydrophobic transmembrane domains (TMDs) can be exposed to the aqueous cytosolic environment before membrane insertion (11–14). These hydrophobic regions must be protected from nonspecific interactions and aggregation to ensure efficient targeting to peroxisomes (13–15). PEX19 functions as a cytosolic chaperone and targeting receptor that maintains the solubility of newly synthesized PMPs and facilitates their delivery to peroxisomes through a membrane receptor, PEX3 (5, 12). Human PEX19 consists of an intrinsically disordered N-terminal domain (NTD) involved in PEX3 binding and a folded C-terminal domain (CTD) responsible for PMP recognition (15–19). Previous work showed that the α1 helix within the CTD plays an important role in substrate recognition and chaperone activity (11, 16, 20). Mutations in or deletion of the α1 helix impair PMP binding and reduce the ability of PEX19 to maintain PMPs in a soluble state (11, 20). However, despite structural insights into PMP peptide recognition by the isolated PEX19 CTD (16), how regions in the CTD contribute to its chaperone activity remains unclear.

One essential peroxisomal membrane protein is PEX26, which plays an essential role in peroxisomal matrix protein import (21, 22). PEX26 anchors the PEX1–PEX6 AAA-ATPase complex to the peroxisomal membrane, thereby facilitating the recycling of the matrix protein import receptor PEX5 (21–23). PEX26 is a tail-anchored (TA) protein with a single TMD near its C-terminus, followed by a short luminal tail (24). Because of this C-terminal TMD, PEX26 is targeted post-translationally to the peroxisomal membrane (11, 25). During this process, PEX19 protects the hydrophobic TMD of PEX26 from aggregation (11, 25). Previous studies have identified two distinct PEX19-binding sites within PEX26, one overlapping the TMD and the other located in the downstream C-terminal tail (CT) (20, 26). Furthermore, basic residues within the PEX26 CT have been shown to be important for PEX19 binding and peroxisomal targeting (25). However, how PEX19 recognizes the PEX26 CT and how this interaction contributes to maintaining PEX26 solubility remain incompletely understood.

In this study, we used AlphaFold3 to predict the structure of the PEX19–PEX26 complex and investigate the role of the PEX26 CT in its interaction with PEX19. AlphaFold3 predictions indicated that deletion of the PEX26 CT reduced the predicted contacts between the PEX26 TMD and PEX19. Analysis of per-residue contacts of the PEX26 CT suggested a previously unknown interaction between the PEX26 CT and the α4 helix of PEX19. We tested the functional importance of the α4 helix by generating a triple-arginine mutant of the PEX19 α4 helix (PEX19-3Rmt), which exhibited a substantial reduction in its ability to maintain PEX26 in a soluble state. Furthermore, binding kinetics analysis indicated that these mutations significantly increased the dissociation rate of the PEX19–PEX26 complex.

Together, we show an essential role of the α4 helix of PEX19 in maintaining PEX26 solubility and the stability of the PEX19–PEX26 complex. More broadly, our findings support a model in which PEX19 may engage in a bidentate interaction with both the TMD and adjacent CT of PEX26, contributing to stable substrate binding that prevents premature dissociation during peroxisomal targeting.

## Results

### The C-terminal tail of PEX26 contributes to its predicted TMD interaction with PEX19

Peroxisomal targeting of several PMPs depends on both TMDs and adjacent sequence elements, including PEX19-binding motifs (27, 28). In the case of the TA protein PEX26, both the TMD and the CT contain targeting information that contributes to proper peroxisomal localization (25, 26). A previous study using immunoprecipitation assays showed that deletion of the PEX26 CT reduced the association between PEX26 and PEX19, suggesting that the CT contributes to the overall PEX19–PEX26 interaction (25). However, whether the PEX26 CT influences the interaction between the PEX26 TMD and PEX19 remains unclear. To investigate this possibility, we used a model substrate consisting of the PEX26 C-terminal region, including the TMD and CT, fused to an N-terminal 2×Strep-SUMO tag (2×Strep-SUMO-PEX26) (Figure 1A). A corresponding CT-deleted variant (PEX26ΔCT) retaining the TMD was also generated. We used AlphaFold3 (29) to predict the structures of PEX19 in complex with these substrates (Figure 1B, C).

**Figure 1.**
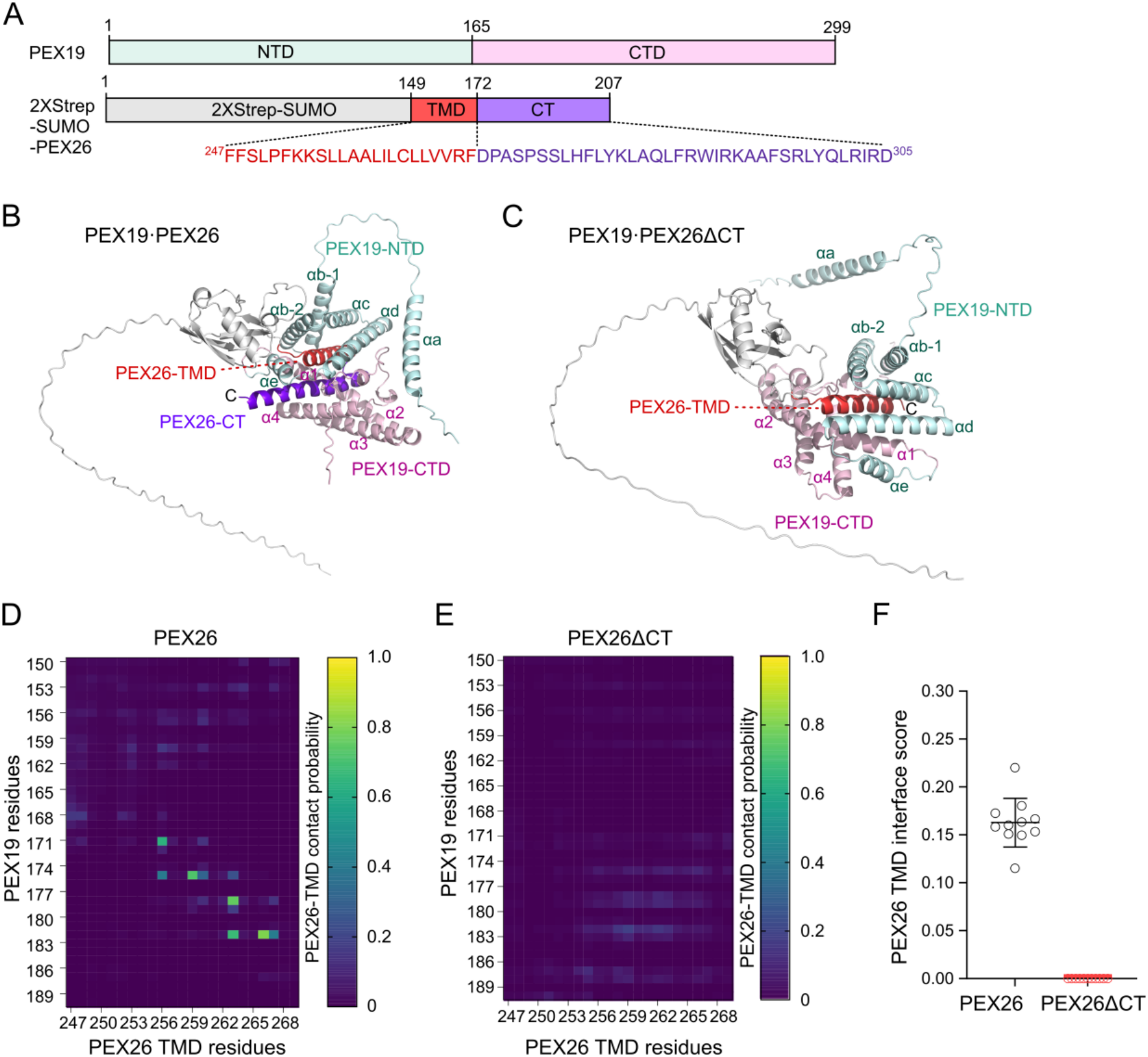
AlphaFold3 analysis of the PEX19–PEX26 and PEX19–PEX26ΔCT complexes. A, schematic representation of PEX19 and the 2×Strep-SUMO-PEX26 construct. Numbers above the bar indicate positions in the fusion protein, and superscripts in the sequence indicate residue numbers of native human PEX26. B and C, representative AlphaFold3-predicted structures of PEX19 in complex with PEX26 (B) or PEX26ΔCT (C). The structures are colored as follows: PEX19 NTD, cyan; PEX19 CTD, pink; PEX26 TMD, red; PEX26 CT, purple; and 2×Strep-SUMO tag, gray. D and E, heatmaps of mean residue-pair contact probabilities between PEX19 residues 150–190 and the TMD of PEX26 (D) or PEX26ΔCT (E). PEX26 residue numbers refer to the native sequence. F, Comparison of PEX26 TMD interface scores. Data in (F) are presented as mean ± SD (n = 11 independent AlphaFold3 predictions per condition).

In the predicted structure of the PEX19–PEX26 complex, the PEX26 TMD was positioned adjacent to the α1 helix of the PEX19 CTD (Figures 1B and S1B). Contact probability analysis revealed prominent predicted contacts between the PEX26 TMD and several hydrophobic residues in the PEX19 α1 helix, including I171, M175, I178, and L182 (Figure 1D and S1B). This interaction pattern is consistent with previous studies identifying the α1 helix as a major PMP-binding region of PEX19 (11, 16). To quantitatively assess the predicted TMD interface, we calculated a TMD interface score by summing the contact probabilities of confident residue pairs between PEX19 and the PEX26 TMD and normalizing the sum to the TMD length. Notably, deletion of the PEX26 CT markedly reduced the TMD interface score, despite retention of the TMD (Figure 1F and Figure S1C). Consistently, residue-level contact probabilities between the PEX26 TMD and PEX19 were substantially decreased in the PEX26ΔCT complex (Figure 1D, E).

Furthermore, the interface predicted TM-score (ipTM), which assesses confidence in the predicted interchain arrangement, decreased from approximately 0.54 for the PEX19– PEX26 complex to 0.19 for the PEX19–PEX26ΔCT complex (Figure S1A), with an inversion of the TMD orientation relative to PEX19 (Figure S1B, C). However, the low ipTM of the PEX19–PEX26ΔCT model limits confidence in this predicted orientation change. Nonetheless, together with the reduced contact probabilities (Figure 1D, E), these findings suggest that the PEX26 CT helps maintain the predicted interaction interface between the PEX26 TMD and PEX19.

### The PEX26 CT is required for PEX19-mediated protection of PEX26 from aggregation

To determine whether the PEX26 CT is necessary for PEX19 to maintain PEX26 solubility, we monitored PEX26 aggregation using sedimentation and turbidity assays (Figure 2A). The sedimentation assay allows us to monitor the endpoint of the reaction, while the turbidity assay allows us to monitor the aggregation in real time. Recombinant PEX26 and PEX26ΔCT were purified in the presence of 0.05% LDAO (n-Dodecyl-N,N-Dimethylamine-N-Oxide) (15). Upon dilution into aqueous assay buffer, these proteins aggregated in the absence of PEX19, providing a system to assess the ability of PEX19 to suppress aggregation. In the sedimentation assay, both PEX26 and PEX26ΔCT proteins were predominantly recovered in the pellet fractions in the absence of PEX19 (Figure 2B, C). In contrast, the addition of a twofold molar excess of PEX19 (3 μM) relative to either PEX26 construct (1.5 μM) substantially increased the recovery of PEX26 in the soluble fraction, whereas PEX26ΔCT remained largely insoluble (Figure 2B, C).

**Figure 2.**
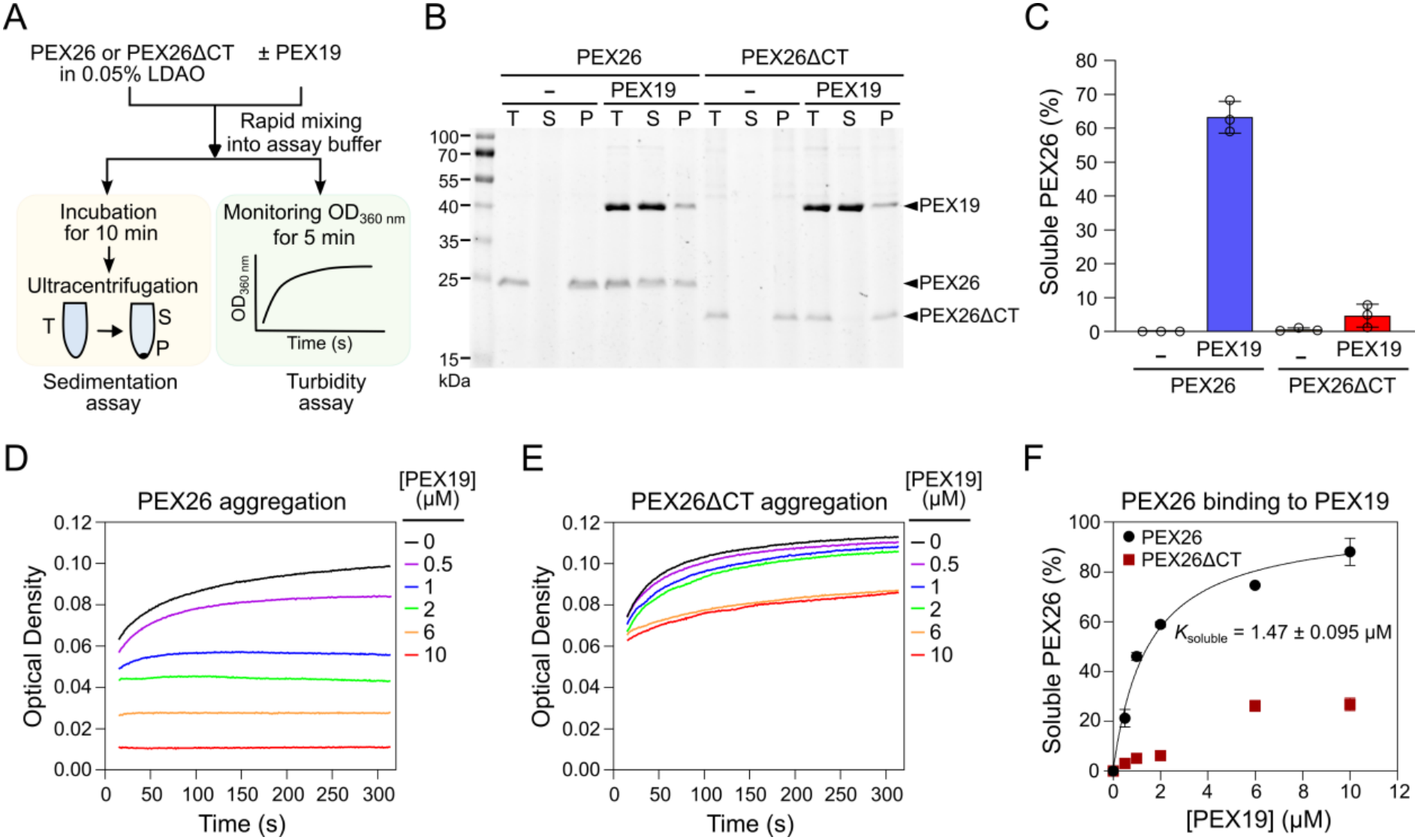
Deletion of the PEX26 CT markedly reduces PEX19 chaperone activity. A, schematic representation of the sedimentation and turbidity assays used to assess PEX19 chaperone activity. For the sedimentation assay, reaction mixtures were incubated for 10 min and subjected to ultracentrifugation, followed by SDS-PAGE analysis. T, S, and P denote total, soluble, and pellet fractions, respectively. For the turbidity assay, the optical density at 360 nm was monitored for 5 min. B, representative SDS-PAGE gel image of sedimentation assays performed with PEX26 or PEX26ΔCT (1.5 μM) in the absence or presence of PEX19 (3 μM). C, quantification of the soluble fractions of PEX26 and PEX26ΔCT from the sedimentation assays in (B). D and E, time courses of aggregation of PEX26 (D) and PEX26ΔCT (E) (1.5 μM each) in the presence of the indicated concentrations of PEX19. F, quantification of soluble PEX26 and PEX26ΔCT as a function of PEX19 concentration. The apparent *K*_soluble_ value for PEX26 was determined by fitting the data using the equation described in the Methods. All values in (C) and (F) are reported as mean ± SD, with n = 3. Error bars smaller than the symbols may not be visible.

We next monitored the aggregation of PEX26 and PEX26ΔCT using turbidity assays with increasing PEX19 concentrations (Figure 2D, E). In the absence of PEX19, both PEX26 and PEX26ΔCT exhibited time-dependent increases in turbidity, indicating rapid aggregation. PEX19 effectively suppressed PEX26 aggregation in a concentration-dependent manner, whereas its ability to suppress PEX26ΔCT aggregation was substantially reduced (Figure 2D, E). To quantify PEX19 chaperone activity for PEX26, we determined the apparent *K*_soluble_, defined as the PEX19 concentration at which the fraction of PEX26 remaining soluble reaches half of its maximum value. The apparent *K*_soluble_ for PEX26 was 1.47 ± 0.095 μM (Figure 2F). In contrast, PEX19 exhibited markedly reduced chaperone activity for PEX26ΔCT, with only approximately 27% remaining soluble even at the highest PEX19 concentration tested (10 μM), compared with 88% for PEX26 (Figure 2F). Together, these results indicate that the PEX26 CT is required for efficient PEX19-mediated protection of PEX26 from aggregation.

### AlphaFold3 analysis suggests interaction between the PEX19 α4 helix and the PEX26 CT

Having established the importance of the PEX26 CT for efficient PEX19-mediated protection from aggregation, we next sought to identify regions of PEX19 involved in recognizing the PEX26 CT. To this end, we re-analyzed the AlphaFold3-predicted PEX19–PEX26 complex structures obtained from 11 independent runs (Figure 1B). Analysis of per-residue PEX26 CT contact scores revealed predicted interactions involving residues in the α1, α2, and α4 helices of PEX19 (Figure 3A, B). Given that the α1 helix primarily recognizes PMPs (11, 16) and our previous work demonstrated that the α4 helix of engineered PEX19 (M255F/Q259V) interacts with the N17 domain of mutant huntingtin (30), we focused on the interactions in the α4 helix region. Notably, three residues clustered within the α4 helix (M255, Q256, and Q259) exhibited relatively high PEX26 CT contact scores (Figure 3B). In the predicted structure, these residues were positioned near Y281, K282, and R288 in the PEX26 CT (Figure 3A). A previous study also showed that combined serine substitutions of four basic residues in the PEX26 CT (K282, R288, R291, and K292) reduced PEX19 binding (25). These observations suggested that the α4 helix of PEX19 might be involved in the interaction with the PEX26 CT.

**Figure 3.**
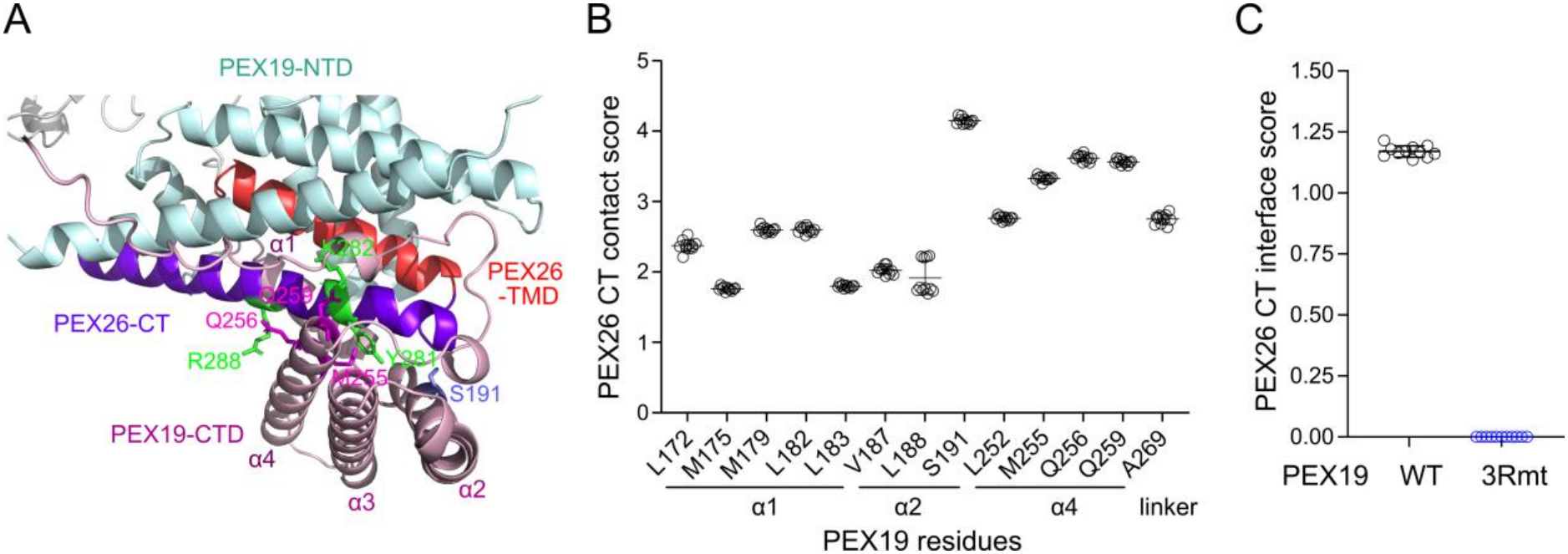
The PEX26 CT is predicted to contact the PEX19 α4 helix. A, representative AlphaFold 3 model of the PEX19–PEX26 complex. The PEX19 NTD (pale cyan), PEX19 CTD (pink; helices α1–α4 are labeled), PEX26 TMD (red), and PEX26 CT (purple) are shown. The side chains of the PEX19 α4 helix residues M255, Q256, and Q259 (magenta), PEX19 S191 (blue), and PEX26 CT residues Y281, K282, and R288 (green) are shown as sticks. B, per-residue contact scores between the indicated PEX19 residues and the PEX26 CT. C, PEX26 CT interface scores for the predicted complexes of PEX26 with either PEX19-WT or PEX19-3Rmt (M255R/Q256R/Q259R). Data in (B) and (C) are presented as mean ± SD (n = 11 independent AlphaFold3 predictions per condition). Error bars smaller than the symbols may not be visible.

To further investigate this possibility, we substituted M255, Q256, and Q259 in the PEX19 α4 helix with arginine (PEX19-3Rmt) to perturb the predicted interaction with the PEX26 CT by introducing positive charges into the interface. We then performed AlphaFold3 predictions of PEX19-3Rmt in complex with PEX26. The PEX26 CT interface score was markedly lower for PEX19-3Rmt than for PEX19-WT (Figure 3C). The ipTM score also decreased from approximately 0.54 to 0.22 (Figure S1A), indicating lower confidence in the predicted interchain arrangement of the mutant complex. Although the low ipTM limits interpretation of the predicted interface, these predictions identify the α4 helix of PEX19 as a candidate region involved in PEX26 CT recognition.

### A triple arginine mutation in the PEX19 α4 helix reduces PEX26 solubility

To determine whether the α4 helix of PEX19 is involved in maintaining PEX26 solubility, we compared the chaperone activities of PEX19-WT and PEX19-3Rmt using sedimentation and turbidity assays. In the sedimentation assay, PEX19-3Rmt was substantially less effective than PEX19-WT at maintaining PEX26 in the soluble fraction (Figure 4A, B). We next assessed the ability of PEX19-3Rmt to suppress PEX26 aggregation using turbidity assays. Although PEX19-3Rmt suppressed PEX26 aggregation in a concentration-dependent manner (Figure 4C), the apparent *K*_soluble_ increased approximately 4.5-fold, from 1.47 ± 0.095 μM for PEX19-WT to 6.62 ± 1.41 μM for PEX19-3Rmt (Figures 2F and 4D), indicating substantially reduced chaperone activity of PEX19-3Rmt. To determine whether the reduced chaperone activity of PEX19-3Rmt was associated with altered structural integrity, we evaluated its solubility and susceptibility to limited trypsin digestion. Both PEX19-WT and PEX19-3Rmt were predominantly recovered in the soluble fraction and exhibited comparable proteolytic patterns (Figure S2A, B). These results suggest that the reduced chaperone activity of PEX19-3Rmt is unlikely to result from PEX19-3Rmt aggregation or gross structural destabilization.

**Figure 4.**
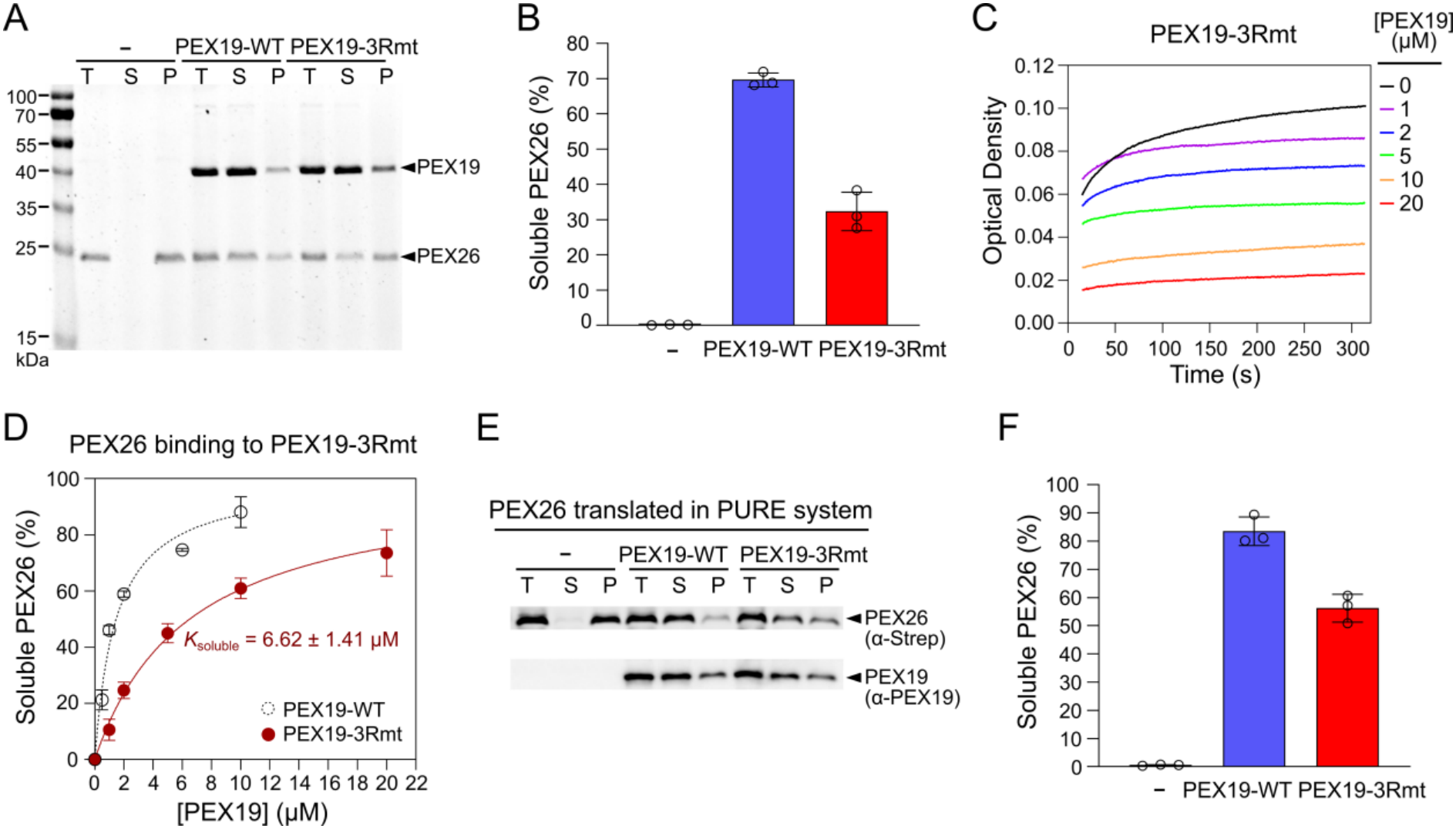
Triple arginine substitutions in the PEX19 α4 helix impair PEX19 chaperone activity toward PEX26. A, representative SDS-PAGE gel of sedimentation assays with 1.5 μM PEX26 in the absence or presence of 3 μM PEX19-WT or PEX19-3Rmt (M255R/Q256R/Q259R). B, quantification of soluble PEX26 from (A). C, time courses of PEX26 (1.5 μM) aggregation in the presence of the indicated concentrations of PEX19-3Rmt. D, quantification of soluble PEX26 as a function of PEX19-3Rmt concentration. The apparent *K*_soluble_ value was determined as described in Methods. PEX19-WT data (open circles and dotted line) are replotted from Figure 2F for comparison. E, sedimentation assay of PEX26 synthesized using the PURE cell-free translation system in the absence or presence of PEX19-WT or PEX19-3Rmt. PEX26 and PEX19 were detected by immunoblotting with anti-Strep and anti-PEX19 antibodies, respectively. F, quantification of soluble PEX26 fractions from (E). All values in (B), (D), and (F) are reported as mean ± SD, with n = 3. Error bars smaller than the symbols may not be visible.

To further assess the role of the PEX19 α4 helix in protecting newly synthesized PEX26 from aggregation, we used the PURE cell-free translation system (31). This system lacks endogenous cytosolic chaperones and thus allows us to directly evaluate the contribution of PEX19 to PEX26 solubility under defined conditions. In the absence of PEX19, newly synthesized PEX26 was predominantly recovered in the insoluble fraction (Figure 4E). In contrast, the addition of PEX19-WT significantly increased PEX26 solubility, whereas PEX19-3Rmt was less effective (Figure 4E, F). Together, these results indicate that the α4 helix of PEX19 plays an important role in maintaining the solubility of newly synthesized PEX26.

### The PEX19 α4 helix promotes the kinetic stability of the PEX19–PEX26 complex

The reduced chaperone activity of PEX19-3Rmt may arise from inefficient interaction with PEX26. To directly test this, we monitored PEX19**–**PEX26 interaction in real-time using Bio-Layer Interferometry (BLI). PEX19 was immobilized on the optical probe, and the change in signal was monitored at different concentrations of PEX26. To avoid any artifacts that may arise from PEX26 aggregation, the assay was performed in the presence of 0.025% LDAO. While we observed comparable association rates for both PEX19-WT and PEX19-3Rmt, there was virtually no dissociation signal from PEX19-WT (Figure S3A, B). This result indicates a hyper-stable interaction between PEX19-WT and PEX26, which is significantly destabilized in the α4-helix mutant (PEX19-3Rmt). To better visualize this difference, we averaged the dissociation curves across different PEX26 concentrations, which clearly shows a significant increase in dissociation rate with the mutant (Figure 5A).

**Figure 5.**
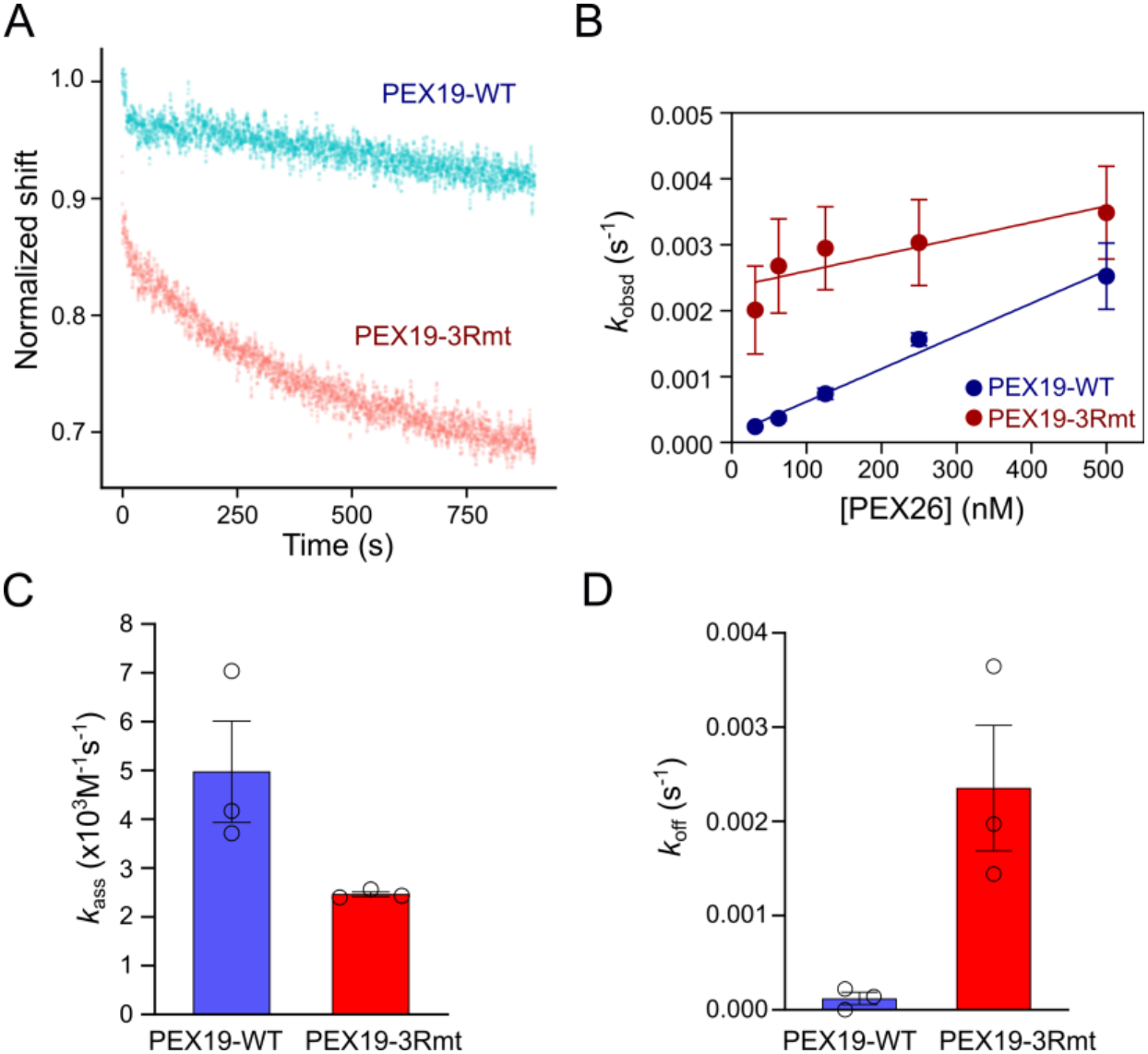
Mutations in the PEX19 α4 helix reduce the kinetic stability of the PEX19– PEX26 complex. A, normalized BLI dissociation curves of PEX26 from PEX19-WT and PEX19-3Rmt. Dissociation curves obtained at different PEX26 concentrations were normalized to the BLI response at the onset of dissociation and averaged. B, observed rate constants (*k*_obsd_) obtained by fitting the association phase for PEX26 binding to PEX19-WT and PEX19-3Rmt, plotted against PEX26 concentration. C and D, association rate constants (*k*_ass_) (C) and dissociation rate constants (*k*_off_) (D) for the interactions of PEX26 with PEX19-WT and PEX19-3Rmt, determined from the linear fits in Figure S3. Data in (B-D) are presented as mean ± SEM, with n=3. Error bars smaller than the symbols may not be visible.

Because we could not reliably fit the dissociation curves to calculate the rates from PEX19-WT data, we instead estimated the dissociation rate (*k*_off_) from the y-intercept of a linear fit of the observed rate (*k*_obsd_) versus PEX26 concentration (Figure 5B and S3C-E). While the association rates showed a mild difference (∼2-fold) between PEX19-WT and PEX19-3Rmt (Figure 5C), we observed a ∼20-fold increase in the dissociation rate in PEX19-3Rmt compared to PEX19-WT (Figure 5D). Thus, while PEX19-3Rmt can initially interact with PEX26 at a rate comparable to PEX19-WT, it dissociates significantly faster. This result provides a molecular explanation for the reduced ability of PEX19-3Rmt to prevent PEX26 aggregation (Figure 4). Together, these results demonstrate an important role of the α4 helix of PEX19 in stabilizing the interaction with PEX26, potentially through the C-terminal tail. Moreover, our results establish the necessity of bidentate interactions between PEX19 and PEX26 (α1 helix (PEX19)-TMD (PEX26) and α4 helix (PEX19)-CT (PEX26)) to protect PEX26 during its transit to peroxisomes.

## Discussion

In this study, we identify a previously unrecognized role for the α4 helix of PEX19 in maintaining the solubility of PEX26 by stabilizing the PEX19–PEX26 complex. Together with previous studies (11, 16, 25), we propose a model in which PEX19 protects PEX26 from aggregation through bidentate interactions involving both the TMD and CT of PEX26 (Figure 6). Upon release from the ribosome, PEX26 is prone to aggregation due to its exposed hydrophobic TMD. In our proposed model, PEX19 rapidly captures PEX26 through the engagement of its TMD and CT with the α1 and α4 helices of PEX19, respectively (step 1).

**Figure 6.**
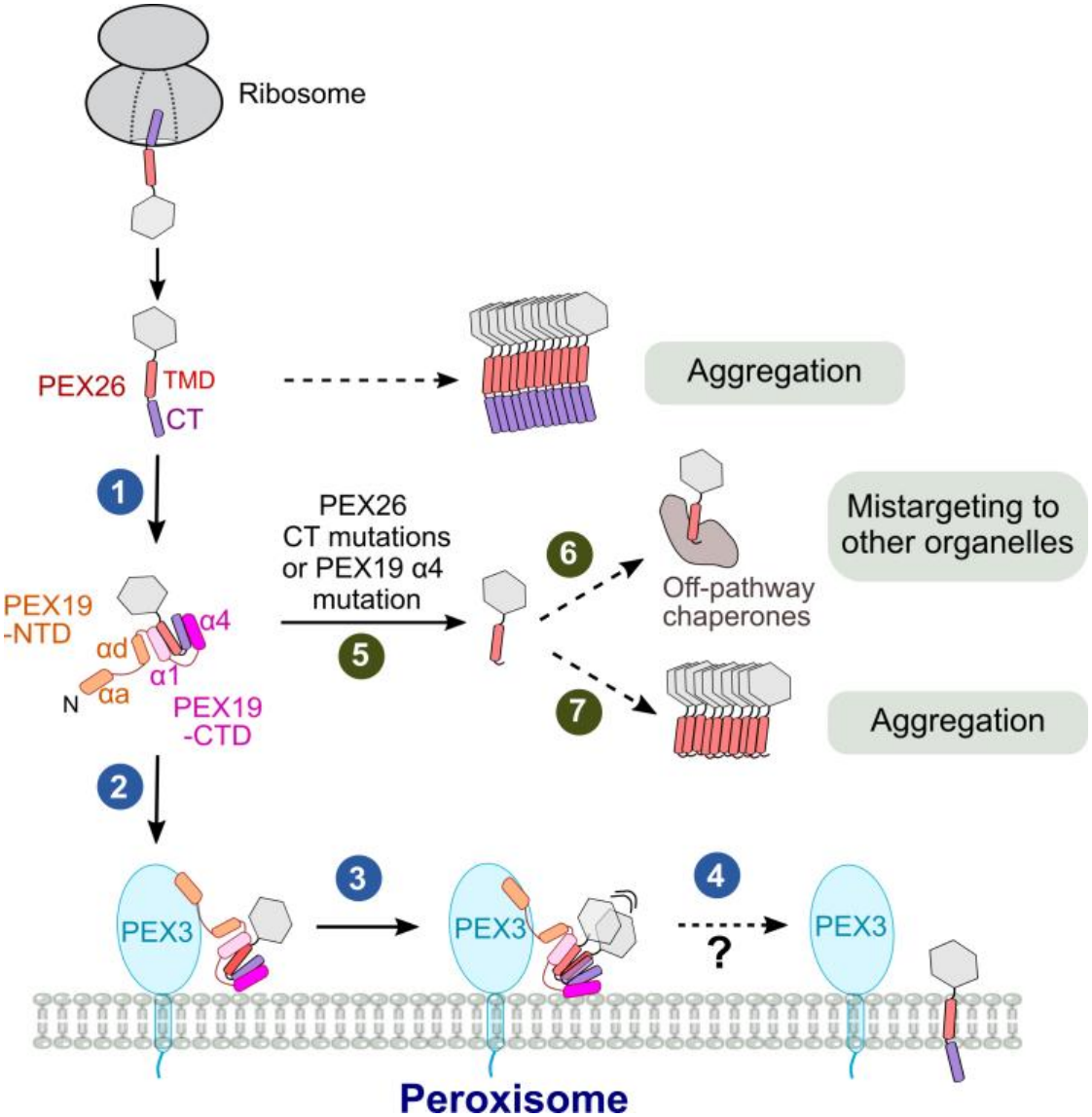
Proposed model for PEX19-mediated protection of PEX26 during peroxisomal targeting. After translation, PEX26 is captured by PEX19 through a bidentate interaction (PEX26 TMD–PEX19 α1 and PEX26 CT–PEX19 α4) (step 1). The resulting complex is recruited to the peroxisomal membrane through the interaction between the PEX19 NTD and PEX3 (step 2), followed by release of PEX26 from PEX19 (step 3) and membrane insertion (step 4). Disruption of the proposed interaction between the PEX26 CT and the PEX19 α4 helix may destabilize the complex and promote premature dissociation of PEX26 (step 5), thereby increasing the risk of capture by off-pathway chaperones and subsequent mistargeting (step 6) or aggregation (step 7). Dashed arrows and the question mark indicate proposed or mechanistically unresolved steps.

This bidentate interaction stabilizes the PEX19–PEX26 complex, thereby minimizing premature substrate dissociation during peroxisomal targeting. The complex is subsequently recruited to the peroxisomal membrane through the interaction between the PEX19 NTD and PEX3 (step 2), followed by substrate release and membrane insertion (steps 3 and 4).

Disruption of the proposed interaction between PEX19 and the PEX26 CT destabilizes the complex, promoting premature dissociation of PEX26 (step 5). Consequently, PEX26 with an exposed hydrophobic TMD may be captured by off-pathway chaperones, potentially resulting in mistargeting to other organelles (step 6), or undergo aggregation (step 7). Thus, the proposed interaction between the PEX26 CT and the α4 helix of PEX19 may serve as a second anchor to stabilize the chaperone–substrate complex during cytosolic transit, thereby maintaining PEX26 solubility prior to membrane insertion.

The chaperone functions of PEX19 rely on the coordinated action of multiple structural elements. Early domain-mapping and structural studies established the CTD as the principal PMP-binding domain and identified the α1 helix as a major determinant of PMP recognition (20, 32). Farnesylation has also been shown to modulate PMP recognition by inducing conformational rearrangements of the α1 helix and the C-terminal lid (16, 33).

Beyond the CTD, the αd helix within the NTD contributes to substrate protection and PEX3-mediated substrate release, further highlighting the functional specialization of individual helices within PEX19 (11, 15). In addition, M255 within the α4 helix has previously been implicated in intramolecular recognition of the farnesyl group (16), and engineering of this helix has enabled PEX19 to bind a non-native substrate (30). Our findings extend these observations by implicating the α4 helix in the recognition of a physiological PMP substrate. The proposed involvement of the α4 helix in PEX26 CT recognition provides a potential mechanistic basis for previous observations that PEX26 contains two distinct PEX19-binding sites and that basic residues within its CT contribute to PEX19 binding and proper peroxisomal targeting (25, 26). Collectively, these observations suggest that PMP recognition by PEX19 involves additional structural determinants within the CTD beyond the well-characterized substrate-binding region of the α1 helix.

Beyond maintaining substrate solubility, recognition of both the TMD and the CT of PEX26 by PEX19 may contribute to the fidelity of peroxisomal TA protein targeting. Organelle-specific targeting of TA proteins is influenced by the interplay between TMD hydrophobicity and CT charge, with mitochondrial and peroxisomal TA proteins generally possessing positively charged CTs (14, 34). Positively charged CTs serve as determinants of substrate discrimination at the ER by limiting TA protein insertion via both the guided entry of tail-anchored proteins (GET) pathway and the ER membrane protein complex (EMC) pathway (35, 36). In the yeast GET pathway, positively charged CTs are tolerated during substrate capture by Sgt2 and subsequent transfer to Get3, whereas CT charge-dependent discrimination occurs primarily at the membrane insertion step (35). In contrast to this insertion-stage discrimination, our results suggest that recognition of the PEX26 CT by PEX19 contributes to the kinetic stability of the chaperone–substrate complex prior to membrane insertion. The reduced kinetic stability of the complex between PEX19-3Rmt and PEX26 (Figure 5A, D) suggests that the proposed interaction between the PEX26 CT and the α4 helix of PEX19 would help prevent premature substrate dissociation. Such premature dissociation may compromise targeting fidelity by allowing inappropriate interactions with cytosolic factors (15). Disruption of the PEX19-binding site within the PEX26 CT has been shown to result in mitochondrial mislocalization of PEX26 (25, 26). In addition, other peroxisomal TA proteins have been found to localize to mitochondria in PEX19-deficient cells (37). These observations raise the possibility that targeting signals contribute not only to substrate recognition but also to the stability of chaperone–substrate complexes during cytosolic transit. Through this proposed bidentate mode of recognition, PEX19 may couple substrate protection to targeting fidelity, thereby reducing the risk of aggregation and mistargeting (Figure 6).

Structural characterization of chaperone–substrate complexes involving membrane proteins is technically challenging due to the aggregation propensity of hydrophobic TMDs. We therefore combined AlphaFold3-based structural predictions with biochemical and kinetic analyses to investigate how PEX19 recognizes and protects PEX26. Although our findings are consistent with the proposed bidentate interaction model, direct contacts between the α4 helix and the PEX26 CT remain to be experimentally demonstrated, and potential allosteric effects of the mutations cannot be excluded. Another important question is how PEX19 balances stable substrate binding during cytosolic transit with efficient substrate release at the peroxisomal membrane. Given the established roles of PEX3 and the αd helix in substrate release (11, 15), it will be important to determine how these elements regulate the proposed bidentate interaction to facilitate substrate release. Furthermore, future studies should determine whether this bidentate mode of recognition extends to other peroxisomal TA proteins and multi-spanning PMPs, and whether it contributes to targeting fidelity. Addressing these questions will help elucidate how PEX19 coordinates substrate recognition, protection, and release during peroxisomal membrane protein biogenesis.

### Experimental procedures

#### AlphaFold3 structure prediction and interface analysis

Protein complex structures were predicted using AlphaFold3 via the AlphaFold Server (29). PEX19 (full-length, residues 1-299) was modeled in complex with 2×Strep-SUMO-PEX26 (native residues 247–305) or its C-terminal deletion construct (PEX26ΔCT, lacking residues 270-305). Additional predictions were performed using the PEX19 triple-arginine mutant (M255R/Q256R/Q259R, designated 3Rmt) in complex with PEX26. Eleven independent AlphaFold3 prediction runs were performed for each condition, and the top-ranked model from each run was analyzed. PEX19 and the PEX26-containing construct were designated as chains A and B, respectively.

Residue-level contact probabilities and predicted aligned error (PAE) values were extracted from AlphaFold3 full_data_0.json files using custom Python scripts. Residues were identified using token_chain_ids and token_res_ids. Previous studies have evaluated predicted protein interfaces using interchain contacts and confidence metrics (38, 39).

Symmetric PAE (PAE_sym) was calculated as the mean of the two directional PAE values:

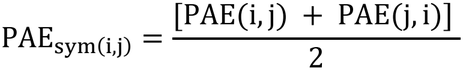

In this study, confident predicted contacts were operationally defined as residue pairs with contact probability ≥0.5 and PAE_sym ≤5 Å. The PEX26 TMD and CT were defined as residues 247-269 and 270-305, respectively, according to the native human PEX26 residue number. For each model, region-specific interface scores were calculated by summing the contact probabilities of confident contacts between the entire PEX19 chain and the corresponding PEX26 region, followed by normalization to the region length (23 residues for TMD and 36 residues for CT). These scores represent cumulative predicted interface contacts rather than binding probabilities.

Residue-pair contact probabilities have previously been used to characterize local predicted protein interfaces (40). For contact probability heatmaps, values for PEX19 residues 150-190 and PEX26 TMD residues 247-269 were averaged for each residue pair across 11 independent AF3 predictions. The resulting 41 × 23 matrices were visualized using a common color scale ranging from 0 to 1. Unlike interface scores, heatmaps displayed mean contact probabilities without confidence-based filtering.

To identify PEX19 residues contributing to the predicted PEX26 CT interface, per-residue CT contact scores were calculated for all PEX19 residues by summing the contact probabilities of confident contacts with PEX26 CT. Scores were calculated separately for each of the 11 independent AF3 predictions without normalization to CT length.

The interface predicted TM-score (ipTM) was obtained directly from AlphaFold3 prediction outputs to assess confidence in the predicted interchain arrangement (29). Interface scores and ipTM values were summarized as mean ± standard deviation (SD) across 11 independent predictions per condition. Individual predictions were displayed as scatter plots using GraphPad Prism.

#### Protein expression and purification

2×Strep-SUMO-PEX26 (residues 247-305) and 2×Strep-SUMO-PEX26ΔCT (residues 247-269) were expressed in BL21 Star^TM^ (DE3) (Invitrogen) with 0.1 mM IPTG at 37 ℃ for 1 h. Cells were resuspended in Buffer A (20 mM Tris-HCl (pH 8.0), 300 mM NaCl, 4 mM 2-Mercaptoethanol, 10% glycerol) supplemented with Benzonase (Millipore) and cOmplete EDTA-free protease inhibitor cocktail (Roche). Cell suspensions were incubated with 0.5% n-Dodecyl-N,N-Dimethylamine-N-Oxide (LDAO, Anatrace) and 1×CelLytic^TM^ B Cell Lysis Reagent (Sigma) at room temperature (25 ℃) for 40 min. The lysates were centrifuged at 19,650 ×g for 25 min. The supernatant was diluted 3-fold with Buffer A and loaded onto Strep-Tactin Sepharose resin (IBA Lifesciences). The resin was washed with Buffer A containing 0.05% LDAO, and bound proteins were eluted with 15 mM D-desthiobiotin (Sigma). Subsequently, the eluted proteins were dialyzed against Buffer B (20 mM HEPES (pH 7.5), 300 mM NaCl, 10% glycerol, 0.05% LDAO) for 3 h, concentrated with Amicon Ultra centrifugal filters (10 kDa MWCO, Millipore), and stored at -80 ℃.

His-TEV-PEX19-WT and His-TEV-PEX19-3Rmt (M255R/Q256R/Q259R) were expressed in BL21 Star^TM^ (DE3) cells by induction with 0.5 mM IPTG at 18 °C overnight. Cells were resuspended in Buffer C (20 mM Tris-HCl (pH 8.0), 300 mM NaCl, 2 mM 2-mercaptoethanol, 10 mM imidazole, and 10% glycerol) supplemented with cOmplete EDTA-free protease inhibitor cocktail and lysed by sonication. The lysates were centrifuged at 19,650 ×g for 20 min, and the supernatants were incubated with Ni-NTA agarose resin (Qiagen) at 4 °C for 1 h. The resin was washed with Buffer C, and bound proteins were eluted with Buffer C containing 300 mM imidazole. The eluted proteins were dialyzed against Buffer D (20 mM HEPES (pH 7.5), 150 mM NaCl, and 10% glycerol) and stored at - 80 °C.

#### Sedimentation assay

40 µM 2×Strep-SUMO-PEX26 stored in Buffer B containing 0.05% LDAO was diluted to a final concentration of 1.5 µM in assay buffer (20 mM HEPES (pH 7.5), 150 mM KOAc, 1 mM DTT), with or without 3 µM PEX19. After incubation at room temperature for 10 min, the reactions were ultracentrifuged at 94,800 ×g for 30 min using TLA 45 rotor (Beckman Coulter). Total input (T), soluble (S), and pellet (P) fractions were resolved by SDS-PAGE and the gels were stained with SimplyBlue SafeStain (Invitrogen). Stained gels were imaged using ChemiDoc MP imaging system (Bio-Rad) and quantified using Image Lab software (Bio-Rad).

For sedimentation analysis of newly synthesized PEX26, *in vitro* translation was performed using the PURE system according to the manufacturer’s instructions (New England Biolabs). PURE translation reactions (12.5 µL) were incubated in the absence or presence of 1 µM PEX19 at 30 °C for 90 min. The reactions were then diluted with an equal volume (12.5 µL) of assay buffer and ultracentrifuged at 94,800 ×g for 150 min at 4 °C. The T, S, and P fractions were analyzed by SDS–PAGE followed by Western blotting. PEX26 and PEX19 were detected using anti-Strep (GenScript) and anti-PEX19 (Novus Biologicals) antibodies, respectively. Western blots were imaged using a ChemiDoc MP Imaging System (Bio-Rad), and band intensities were quantified using Image Lab software (Bio-Rad).

#### Turbidity assay

Purified 2×Strep-SUMO-PEX26 (approximately 200 µM in Buffer B) protein was diluted to a final concentration of 1.5 µM in assay buffer containing varying concentrations of PEX19. Turbidity measurements were initiated 15 s after dilution and monitored in real time by measuring the optical density at 360 nm using a UV-visible spectrophotometer (OPTIZEN Alpha, KLAB). The apparent solubility of PEX26 (S_obsd_) was calculated from the percentage decrease in OD360 at 5 min in the presence of PEX19 relative to PEX26 alone.

The data were plotted against PEX19 concentration and fitted to the following equation, where S_max_ represents the maximum apparent solubility at saturating PEX19 concentrations, and *K*_soluble_ is the PEX19 concentration required to achieve half-maximal apparent solubility.

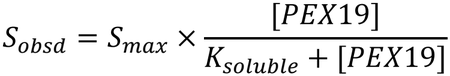

#### Limited proteolysis of PEX19 proteins

PEX19 proteins (20 µM) were incubated in the digestion buffer (20 mM HEPES (pH 7.5), 150 mM NaCl, 1 mM DTT, 10% glycerol) with 1.5 µg/mL trypsin (Sigma) at 37 °C. At the indicated time points, 12 µL aliquots were collected, mixed with SDS sample buffer, and heated at 95 °C for 5 min to terminate proteolysis. Subsequently, 5 µL of each sample was loaded onto a 12.5% Tris-glycine polyacrylamide gel and analyzed by SDS-PAGE. The gel was stained with SimplyBlue SafeStain (Invitrogen).

#### Biolayer interferometry (BLI)

BLI was performed using Gator Prime (GatorBio) following standard protocol, except using in-house assay buffer (20 mM KHEPES, 150 mM KOAc, 0.025% LDAO). His-PEX19 proteins were diluted to 1 µM in the assay buffer and loaded onto anti-His probe (GatorBio Cat. 160009) until we observed 0.25 nm shift. After a wash step, the probes were dipped into wells with different concentrations of 2×Strep-SUMO-PEX26 (0 nM, 31.25 nM, 62.5 nM, 125 nM, 250 nM, 500 nM) to monitor association. The probes were then transferred to wells with assay buffer only to monitor dissociation. The signal change from 0 nM PEX26 was subtracted from the rest of the traces to account for signal fluctuations, and the resulting data were fit using the analysis software provided by GatorBio. The observed rate constants (*k*_obsd_) were obtained by fitting the association phase and plotted against PEX26 concentration. The association rate constant (*k*_ass_) and dissociation rate constant (*k*_off_) were determined by linear regression using the following equation:

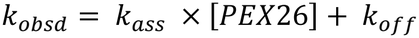

where *k*_ass_ and *k*_off_ correspond to the slope and y-intercept of the linear fit, respectively. Each replicate experiment was performed using a new set of probes and newly diluted proteins on separate plates.

## Data Availability

The data that support the findings of this study are available from the corresponding authors upon reasonable request.

## Supporting information

This article contains supporting information.

## Acknowledgements

We thank Mir Mobin for assisting with protein expression.

## Author Contribution

J. H. L. and H. C. conceptualization; E. L., M. W. A., J. H. L., and H. C. investigation; E. L., M. W. A., J. H. L., and H. C. methodology; E. L., M. W. A., J. H. L., and H. C. validation; E. L., M. W. A., J. H. L., and H. C. visualization; E. L., M. W. A., J. H. L., and H. C. software; E. L., M. W. A., J. H. L., and H. C. formal analysis; E. L., J. H. L., and H. C. data curation; E. L., J. H. L., and H. C. writing–review and editing; E. L., J. H. L., and H. C. writing–original draft; J. H. L. and H. C. funding acquisition; J. H. L. and H. C. supervision..

## Funding and additional information

M.W.A. was supported by the Chemical Biology Training Program grant from the National Institute of Health (T32GM136572). This work was supported by the National Research Foundation of Korea (NRF) grant funded by the Korea government (MSIT) (RS-2026-25478874 to H.C.), and startup funds from Stony Brook University and Renaissance School of Medicine to J.H.L.

## References

1. Smith, J. J., and Aitchison, J. D. (2013) Peroxisomes take shape. Nat Rev Mol Cell Biol. 14, 803–817

2. Walker, C. L., Pomatto, L. C. D., Tripathi, D. N., and Davies, K. J. A. (2018) Redox Regulation of Homeostasis and Proteostasis in Peroxisomes. Physiol Rev. 98, 89–115

3. Ma, C., Agrawal, G., and Subramani, S. (2011) Peroxisome assembly: matrix and membrane protein biogenesis. J Cell Biol. 193, 7–16

4. Fujiki, Y., Okumoto, K., Mukai, S., Honsho, M., and Tamura, S. (2014) Peroxisome biogenesis in mammalian cells. Front Physiol. 5, 307

5. Fang, Y., Morrell, J. C., Jones, J. M., and Gould, S. J. (2004) PEX3 functions as a PEX19 docking factor in the import of class I peroxisomal membrane proteins. J Cell Biol. 164, 863–875

6. Matsuzaki, T., and Fujiki, Y. (2008) The peroxisomal membrane protein import receptor Pex3p is directly transported to peroxisomes by a novel Pex19p- and Pex16p-dependent pathway. J Cell Biol. 183, 1275–1286

7. Kim, P. K., Mullen, R. T., Schumann, U., and Lippincott-Schwartz, J. (2006) The origin and maintenance of mammalian peroxisomes involves a de novo PEX16-dependent pathway from the ER. J Cell Biol. 173, 521–532

8. Schmidt, F., Dietrich, D., Eylenstein, R., Groemping, Y., Stehle, T., and Dodt, G. (2012) The role of conserved PEX3 regions in PEX19-binding and peroxisome biogenesis. Traffic. 13, 1244–1260

9. Waterham, H. R., Ferdinandusse, S., and Wanders, R. J. A. (2016) Human disorders of peroxisome metabolism and biogenesis. Biochim Biophys Acta. 1863, 922–933

10. Matsuzono, Y., Kinoshita, N., Tamura, S., Shimozawa, N., Hamasaki, M., Ghaedi, K., Wanders, R. J., Suzuki, Y., Kondo, N., and Fujiki, Y. (1999) Human PEX19: cDNA cloning by functional complementation, mutation analysis in a patient with Zellweger syndrome, and potential role in peroxisomal membrane assembly. Proc Natl Acad Sci U S A. 96, 2116–2121

11. Chen, Y., Pieuchot, L., Loh, R. A., Yang, J., Kari, T. M. A., Wong, J. Y., and Jedd, G. (2014) Hydrophobic handoff for direct delivery of peroxisome tail-anchored proteins. Nat Commun. 5, 5790

12. Jones, J. M., Morrell, J. C., and Gould, S. J. (2004) PEX19 is a predominantly cytosolic chaperone and import receptor for class 1 peroxisomal membrane proteins. J Cell Biol. 164, 57–67

13. Hegde, R. S., and Keenan, R. J. (2011) Tail-anchored membrane protein insertion into the endoplasmic reticulum. Nat Rev Mol Cell Biol. 12, 787–798

14. Chio, U. S., Cho, H., and Shan, S.-O. (2017) Mechanisms of Tail-Anchored Membrane Protein Targeting and Insertion. Annu Rev Cell Dev Biol. 33, 417–438

15. Oh, J., Kim, D. K., Ahn, S. H., Kim, H. M., and Cho, H. (2024) A dual role of the conserved PEX19 helix in safeguarding peroxisomal membrane proteins. iScience. 27, 109537

16. Emmanouilidis, L., Schütz, U., Tripsianes, K., Madl, T., Radke, J., Rucktäschel, R., Wilmanns, M., Schliebs, W., Erdmann, R., and Sattler, M. (2017) Allosteric modulation of peroxisomal membrane protein recognition by farnesylation of the peroxisomal import receptor PEX19. Nat Commun. 8, 14635

17. Sato, Y., Shibata, H., Nakatsu, T., Nakano, H., Kashiwayama, Y., Imanaka, T., and Kato, H. (2010) Structural basis for docking of peroxisomal membrane protein carrier Pex19p onto its receptor Pex3p. EMBO J. 29, 4083–4093

18. Schmidt, F., Treiber, N., Zocher, G., Bjelic, S., Steinmetz, M. O., Kalbacher, H., Stehle, T., and Dodt, G. (2010) Insights into peroxisome function from the structure of PEX3 in complex with a soluble fragment of PEX19. J Biol Chem. 285, 25410–25417

19. Hattula, K., Hirschberg, D., Kalkkinen, N., Butcher, S. J., and Ora, A. (2014) Association between the intrinsically disordered protein PEX19 and PEX3. PLoS One. 9, e103101

20. Schueller, N., Holton, S. J., Fodor, K., Milewski, M., Konarev, P., Stanley, W. A., Wolf, J., Erdmann, R., Schliebs, W., Song, Y.-H., and Wilmanns, M. (2010) The peroxisomal receptor Pex19p forms a helical mPTS recognition domain. EMBO J. 29, 2491–2500

21. Matsumoto, N., Tamura, S., and Fujiki, Y. (2003) The pathogenic peroxin Pex26p recruits the Pex1p-Pex6p AAA ATPase complexes to peroxisomes. Nat Cell Biol. 5, 454–460

22. Pedrosa, A. G., Francisco, T., Bicho, D., Dias, A. F., Barros-Barbosa, A., Hagmann, V., Dodt, G., Rodrigues, T. A., and Azevedo, J. E. (2018) Peroxisomal monoubiquitinated PEX5 interacts with the AAA ATPases PEX1 and PEX6 and is unfolded during its dislocation into the cytosol. J Biol Chem. 293, 11553–11563

23. Miyata, N., and Fujiki, Y. (2005) Shuttling mechanism of peroxisome targeting signal type 1 receptor Pex5: ATP-independent import and ATP-dependent export. Mol Cell Biol. 25, 10822–10832

24. Buentzel, J., Vilardi, F., Lotz-Havla, A., Gärtner, J., and Thoms, S. (2015) Conserved targeting information in mammalian and fungal peroxisomal tail-anchored proteins. Sci Rep. 5, 17420

25. Yagita, Y., Hiromasa, T., and Fujiki, Y. (2013) Tail-anchored PEX26 targets peroxisomes via a PEX19-dependent and TRC40-independent class I pathway. J Cell Biol. 200, 651–666

26. Halbach, A., Landgraf, C., Lorenzen, S., Rosenkranz, K., Volkmer-Engert, R., Erdmann, R., and Rottensteiner, H. (2006) Targeting of the tail-anchored peroxisomal membrane proteins PEX26 and PEX15 occurs through C-terminal PEX19-binding sites. J Cell Sci. 119, 2508–2517

27. Rottensteiner, H., Kramer, A., Lorenzen, S., Stein, K., Landgraf, C., Volkmer-Engert, R., and Erdmann, R. (2004) Peroxisomal membrane proteins contain common Pex19p-binding sites that are an integral part of their targeting signals. Mol Biol Cell. 15, 3406–3417

28. Halbach, A., Lorenzen, S., Landgraf, C., Volkmer-Engert, R., Erdmann, R., and Rottensteiner, H. (2005) Function of the PEX19-binding site of human adrenoleukodystrophy protein as targeting motif in man and yeast. PMP targeting is evolutionarily conserved. J Biol Chem. 280, 21176–21182

29. Abramson, J., Adler, J., Dunger, J., Evans, R., Green, T., Pritzel, A., Ronneberger, O., Willmore, L., Ballard, A. J., Bambrick, J., Bodenstein, S. W., Evans, D. A., Hung, C.-C., O’Neill, M., Reiman, D., Tunyasuvunakool, K., Wu, Z., Žemgulytė, A., Arvaniti, E., Beattie, C., Bertolli, O., Bridgland, A., Cherepanov, A., Congreve, M., Cowen-Rivers, A. I., Cowie, A., Figurnov, M., Fuchs, F. B., Gladman, H., Jain, R., Khan, Y. A., Low, C. M. R., Perlin, K., Potapenko, A., Savy, P., Singh, S., Stecula, A., Thillaisundaram, A., Tong, C., Yakneen, S., Zhong, E. D., Zielinski, M., Žídek, A., Bapst, V., Kohli, P., Jaderberg, M., Hassabis, D., and Jumper, J. M. (2024) Accurate structure prediction of biomolecular interactions with AlphaFold 3. Nature. 630, 493–500

30. Oh, J., Catherine, C., Kim, E. S., Min, K. W., Jeong, H. C., Kim, H., Kim, M., Ahn, S. H., Lukianenko, N., Jo, M. G., Bak, H. S., Lim, S., Kim, Y. K., Kim, H. M., Lee, S. B., and Cho, H. (2025) Engineering a membrane protein chaperone to ameliorate the proteotoxicity of mutant huntingtin. Nat Commun. 16, 737

31. Shimizu, Y., Inoue, A., Tomari, Y., Suzuki, T., Yokogawa, T., Nishikawa, K., and Ueda, T. (2001) Cell-free translation reconstituted with purified components. Nat Biotechnol. 19, 751–755

32. Fransen, M., Vastiau, I., Brees, C., Brys, V., Mannaerts, G. P., and Van Veldhoven, P. P. (2005) Analysis of human Pex19p’s domain structure by pentapeptide scanning mutagenesis. J Mol Biol. 346, 1275–1286

33. Rucktäschel, R., Thoms, S., Sidorovitch, V., Halbach, A., Pechlivanis, M., Volkmer, R., Alexandrov, K., Kuhlmann, J., Rottensteiner, H., and Erdmann, R. (2009) Farnesylation of pex19p is required for its structural integrity and function in peroxisome biogenesis. J Biol Chem. 284, 20885–20896

34. Costello, J. L., Castro, I. G., Camões, F., Schrader, T. A., McNeall, D., Yang, J., Giannopoulou, E.-A., Gomes, S., Pogenberg, V., Bonekamp, N. A., Ribeiro, D., Wilmanns, M., Jedd, G., Islinger, M., and Schrader, M. (2017) Predicting the targeting of tail-anchored proteins to subcellular compartments in mammalian cells. J Cell Sci. 130, 1675–1687

35. Rao, M., Okreglak, V., Chio, U. S., Cho, H., Walter, P., and Shan, S.-O. (2016) Multiple selection filters ensure accurate tail-anchored membrane protein targeting. Elife. 5, e21301

36. Pleiner, T., Hazu, M., Pinton Tomaleri, G., Nguyen, V. N., Januszyk, K., and Voorhees, R. M. (2023) A selectivity filter in the ER membrane protein complex limits protein misinsertion at the ER. J Cell Biol. 222, e202212007

37. Somborac, T., Lutfullahoglu Bal, G., Fatima, K., Vihinen, H., Paatero, A., Jokitalo, E., Paavilainen, V. O., and Konovalova, S. (2023) The subset of peroxisomal tail-anchored proteins do not reach peroxisomes via ER, instead mitochondria can be involved. PLoS One. 18, e0295047

38. Bryant, P., Pozzati, G., and Elofsson, A. (2022) Improved prediction of protein-protein interactions using AlphaFold2. Nat Commun. 13, 1265

39. Lambourne, L., Yadav, A., Wang, Y., Desbuleux, A., Kim, D.-K., Laval, F., Spirohn-Fitzgerald, K., Cafarelli, T., Pons, C., Kovács, I. A., Jailkhani, N., Schlabach, S., De Ridder, D., Luck, K., Botchkarev, V. V., Debnath, O., Bian, W., Shen, Y., Yang, Z., Mee, M. W., Helmy, M., Jacob, Y., Lemmens, I., Rolland, T., McClain, G. G., Coté, A. G., Gebbia, M., Kishore, N., Knapp, J. J., Mellor, J. C., Memisoglu, G., Reimand, J., Tavernier, J., Cusick, M. E., Zhong, Q., Aloy, P., Hao, T., Charloteaux, B., Roth, F. P., De Las Rivas, J., Falter-Braun, P., Hill, D. E., Calderwood, M. A., Twizere, J.-C., and Vidal, M. (2026) Experimental assessment of AI-based interactome mapping. Nat Commun. 17, 4894

40. Zhang, J. (2026) T3SS effector and regulator discovery by predicting interacting partners of T3SS chaperones in Pseudomonas aeruginosa. Protein Sci. 35, e70551

