## Supplementary Information for "The α4 helix of the membrane protein chaperone PEX19 promotes substrate solubility and complex stability"

* For correspondence: Jae Ho Lee, jaeho.lee.3@stonybrook.edu; Hyunju Cho, hjcho@hallym.ac.kr


This supplementary file includes three figures.

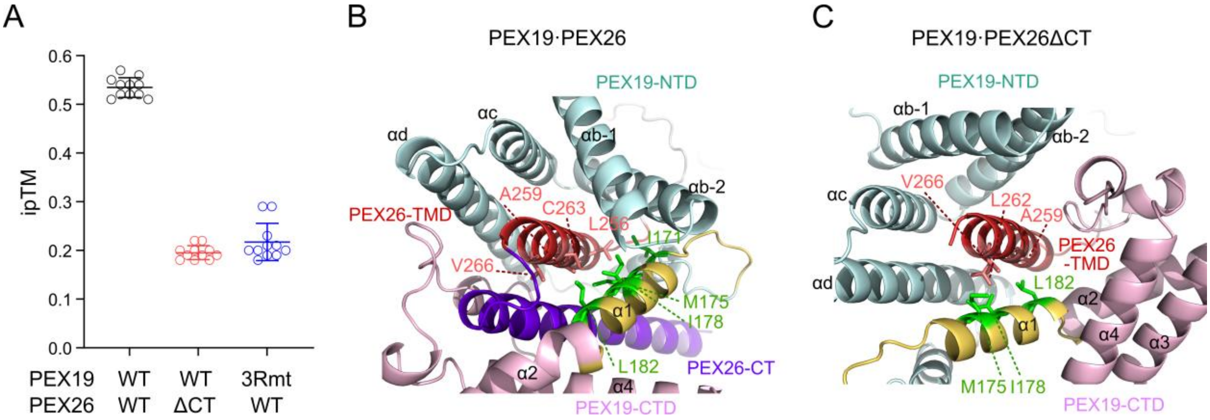


**Figure S1. AlphaFold3 prediction confidence and structural comparison of PEX19–PEX26 complexes.**

A, interface predicted TM-scores (ipTM) for the predicted complexes of PEX19-WT with PEX26 or PEX26ΔCT and of PEX19-3Rmt with PEX26. Each circle represents the top-ranked model from an independent AlphaFold3 prediction run. Data are presented as mean ± SD (n = 11 independent AlphaFold3 predictions per condition). B and C, close-up views of representative AlphaFold3 models of PEX19 in complex with PEX26 (B) or PEX26ΔCT (C), highlighting the predicted TMD-binding interface. The PEX19 NTD (cyan), PEX19 CTD (pink), PEX19 α1 helix (yellow), PEX26 TMD (red), and PEX26 CT (purple) are shown. Side chains of selected residues in the PEX19 α1 helix (green) and the PEX26 TMD (red) are shown as sticks. PEX26 residue numbers refer to the native sequence.

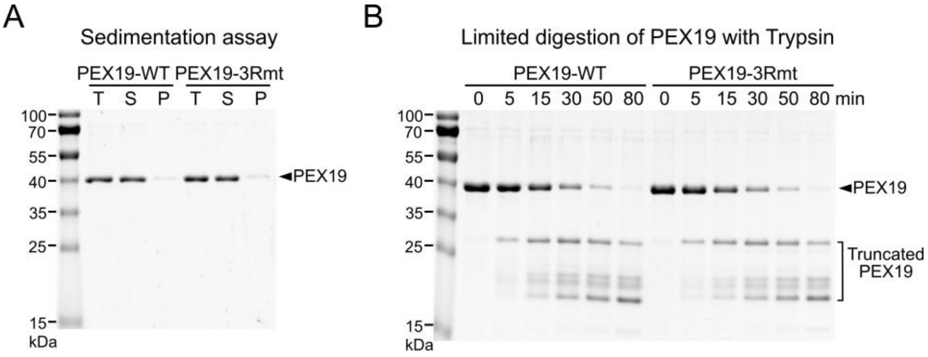


**Figure S2. PEX19-WT and PEX19-3Rmt exhibit comparable solubility and proteolytic profiles.**

A, SDS-PAGE gel image of sedimentation assays performed with 3 μM PEX19-WT or PEX19-3Rmt in the absence of PEX26. Both PEX19-WT and PEX19-3Rmt were predominantly recovered in the soluble fraction. B, SDS-PAGE gel image of limited proteolysis of PEX19-WT and PEX19-3Rmt (20 μM) with 1.5 μg/mL trypsin at 37 °C. Samples were collected at the indicated time points and analyzed by SDS-PAGE. Both proteins exhibited comparable proteolytic patterns.

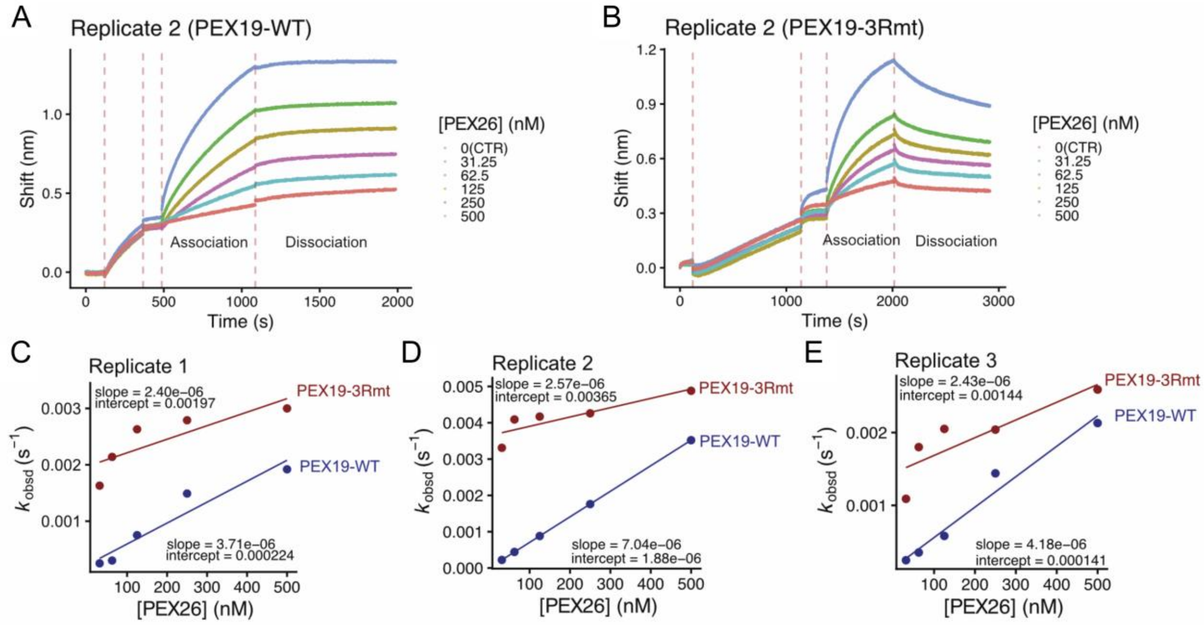


**Figure S3. BLI analysis of PEX26 interactions with PEX19-WT and PEX19-3Rmt.**

A and B, representative BLI sensorgrams of PEX26 binding to PEX19-WT (A) and PEX19-3Rmt (B) from the second independent experiment. The indicated concentrations of PEX26 were used to monitor association and subsequent dissociation. Vertical dashed lines indicate transitions between experimental steps. C-E, observed rate constants ($k_{obsd}$) plotted against PEX26 concentration for three independent experiments. The association rate constants ($k_{ass}$) and dissociation rate constants ($k_{off}$) were determined from the slopes and y-intercepts of the linear fits, respectively.
